# A network model of hippocampal cognitive map formation, stability and drift by regulation of OLM interneurons

**DOI:** 10.64898/2026.12.22.775802

**Authors:** Yuanxiang Gao

## Abstract

During the exploration of a novel environment, hippocampal CA1 neurons rapidly develop place fields to represent a spatial cognitive map of the environment. After formation, place fields are gradually stabilized so that returning to the same environment can recover the previous field locations. Despite stabilized, place cells can still change its field locations in familiar environments after multiple days or weeks, called representation drift. The underlying circuitry mechanisms of cognitive map formation, stabilization and drift are gradually uncovered by emergent experimental studies. However, existing computational models are either over-simplified or lack of experimental support. In this paper, we proposed a computational model of the hippocampal CA1 network that support the formation, stabilization and drift of the cognitive map. In our model, during exposure in a novel environment, place fields are rapidly developed by a BTSP-like plasticity rule with instructive signals generated by VIP interneuron-driven inhibition of OLM interneurons. Newly-formed place fields are gradually stabilized by a potentiation of inhibitory strength from OLM interneurons to pyramidal cells, which suppressed the generation of instructive signals. Our model also uses a stochastically fluctuated intrinsic excitability of pyramidal cells to recapture the drift dynamic of the cognitive map. Therefore, our model provided a network-level understanding of mechanisms underlying a variety of cognitive map phenomena.

## 1. Introduction

The hippocampus has long been considered to represent a cognitve map of the external envionrment by the activity of place cells in CA1 [47]. Extensive experiments demonstrated that the cognitive map of environments is adaptive and dynamic such that place cells rapidly develop or update their firing fields to encode new features of a novel environment [11, 60, 54, 15, 67, 45]. The rapid formation of new place fields is supported by alterations to synaptic weights of spatially-tuned inputs of place cells through a plasticity rule known as behavioral timescale synaptic plasticity (BTSP) [5, 6, 42, 23]. With BTSP, large calcium events at distal dendrites, termed plateau potentials, serve as instructive signals to potentiate the coincident spatially-tuned inputs to develop a place field from scratch [5, 6, 42]. As a result, regulation of the excitability of distal dendrites largely determines the plateau potential generation and modulates the formation of the cognitve map accordingly [67, 37]. Inhibitory interneurons in CA1 are diverse and play an important role for regulating the activity of place cells [65, 50, 31]. Major functional types of interneurons include soma-targeting parvalbumin-expressing (PV) interneurons and distal-dendrite-targeting somatostatin-expressing (SOM) interneurons [58, 65]. Within SOM interneurons, oriens lacunosum moleculare (OLM) interneurons receive feedback excitory inputs from place cells and send inhibitory outputs to the distal dendrites of place cells [65, 50]. They also receive inhibitory inputs from vasoactive intestinal peptide expressing (VIP) interneurons, a special class of inhibitory interneurons that mainly targeted other types of interneurons [65, 50]. The major mechanism for regulating the excitability of distal dendrites of place cells is by suppressing OLM interneurons through activity of VIP interneurons, which is known as a VIP disinhibitory circuit motif also found in cortex [53, 36]. Following this mechanism, when animals enter a novel environment, a transient increase of VIP interneuron activity is accompany with a rapid emergence of new place fields within several laps [45], by inhibiting OLM interneurons and generating a great amount of plateau potentials for BTSP induction [60, 3, 67].

Long-term inhibitory plasticity of interneurons has been widely observed in CA1 [8, 46, 29, 20] and also plays a key role in the formation and stabilization of the cognitive map. During repetitive coactivation with CA1 pyramidal cells, the inhibitory strengths from PV interneurons and SOM-OLM interneurons onto CA1 pyramidal cells underwent inhibitory long-term depression (iLTD) and inhibitory long-term potentiation (iLTP), respectively, which prioritized CA3 inputs over entorhinal cortex layer 3 (EC3) inputs [68]. In a similar vein, during repetitive traversals of a novel environment, the iLTP of inhibitory synases from OLM interneurons decreased the distal dendritic excitability so that probability for generating plateau events gradually decayed to a low-level. This prevents place cells with newly formed fields from further learning and perturbation in other novel environments [68]. As a result, the formation of new place fields in a novel environment only minimally influence place fields developed in previous familiar environments [67, 45].

Besides synaptic plasticity, the intrinsic excitability (e.g. firing thresholds) of CA1 pyramidal cells is also plastic and known to fluctuate over timescales from hours to days [7, 62, 18]. Such intrinsic plasticity played an important role in allocating pyramidal cells to represent a footshock memory [7, 57, 62], so that cells with higher excitability are preferentially allocated. Similarly, highly excitable cells with lower thresholds are preferentially allocated to become place cells while less excitable cells become silent cells [18, 35]. Furthermore, as intrinsic excitability can fluctuate over time, place cells can lose or remap their place fields due to reduced excitability and vice versa for silent cells [10, 51]. This kind of cellular turnover can act as the main mechanism for explaining the drift dynamic of place fields [10, 51], known as representation drift, across days or weeks [74, 24].

The existing computational model of BTSP [42] has modeled the plasticity rule that modifies CA3-CA1 synaptic strength for place field formation. However, the plateau events in the model are generated by simple probabilistic sampling without accounting for interactions of diverse interneurons [67, 45]. While other models have been proposed to account for place field formation [49] and stability [68] under the control of different interneuron types, these are single-neuronal models and lack the important feedback control loop between pyramidal cells and diverse interneurons [25]. As a result, these models fall short in understanding the formation and stability of place fields as a cognitive map, which required a network-level model with mutually competive and interacting neurons. Drift dynamics of CA1 place fields had been accounted for by adding synaptic noise in a Hebbian/anti-Hebbian feedforward network with mutual inhibition [55]. However, there are no experimental studies demonstrating that the synaptic noise or synaptic turnover [4, 52] is the main driver of representation drift in CA1. Despite another model uses fluctuated intinsic excitability in a recurrent network to recapture the turnover (drift) of neurons for encoding a fear memory [13], there remains unclear how fluctuated intinsic excitability can similarly account for representation drift of place cells, with potential interactions with mechanisms of field formation and stability.

All these questions call for a network model that can account for the formation, stability and drift of the hippocampal cognitive map by incorporating recent experimental findings about underlying mechanisms. We therefore proposed a computational model of the CA1 network of interacting pyramidal cells and diverse interneurons. Our model shown that VIP-driven inhibition of OLM interneurons, in combine with a BTSP-like plasticity rule, is adequate to recapture the formation of the cognitive map in a novel environment. By adding backpropagated somatic activity, our model captured the phenomenon of experience-dependent place field shift during cognitive map formation [15, 41]. Our model also suggested that potentiating or depressing the strength of OLM inhibitory synapses onto pyramidal cells can stabilize or destabilize the cognitive map respectively, hence providing a key knob for tuning the stability-flexibility tradeoff of the cognitive map. Furthermore, by using stochastically fluctuated intinsic excitability for pyramidal cells, our model shown drift dynamics of the cognitive map across days through both cellular turnover (between place cells and silent cells) and VIP disinhibition-driven remapping of existing place fields. Therefore, our model reproduced a variety of experimental observations about the cognitive map formation, stability and drift, presenting a more system-level understanding of the functional role played by the hippocampal CA1 network.

## 2. Results

### 2.1 Overview of the model

Our model of CA1 is composed of a set of pyramidal cells that receive excitatory inputs from CA3 and EC3 (Fig 1(a)). CA3 synaptic inputs are spatially tuned and project onto the proximal part of the dendrites of pyramidal cells, which subject to plastic changes (Methods). In contrast, EC3 synaptic inputs only show weak spatial tuning and project onto the distal dendrites [25]. The activity of each EC3 axon has been shown to follow stochastic transitions between on and off states described by a simple two-state Markov chain [25]. Accordingly, we model each synaptic input from EC3 as an on-off Markov chain. Activities of all EC3 inputs are summed at distal dendrites through a non-linear thresholding function to generate plateau potential events. It has been observed that a co-activation of CA3 synaptic inputs with strong dendritic depolarization of CA1 pyramidal cells results in a potentiation of the CA3 to CA1 synaptic strengths [6, 42, 23]. Following this vein, in our model, when the distal dendrites generate plateau potentials, those co-activated CA3 inputs get strengthened (Model details in Methods).

**Figure 1:**
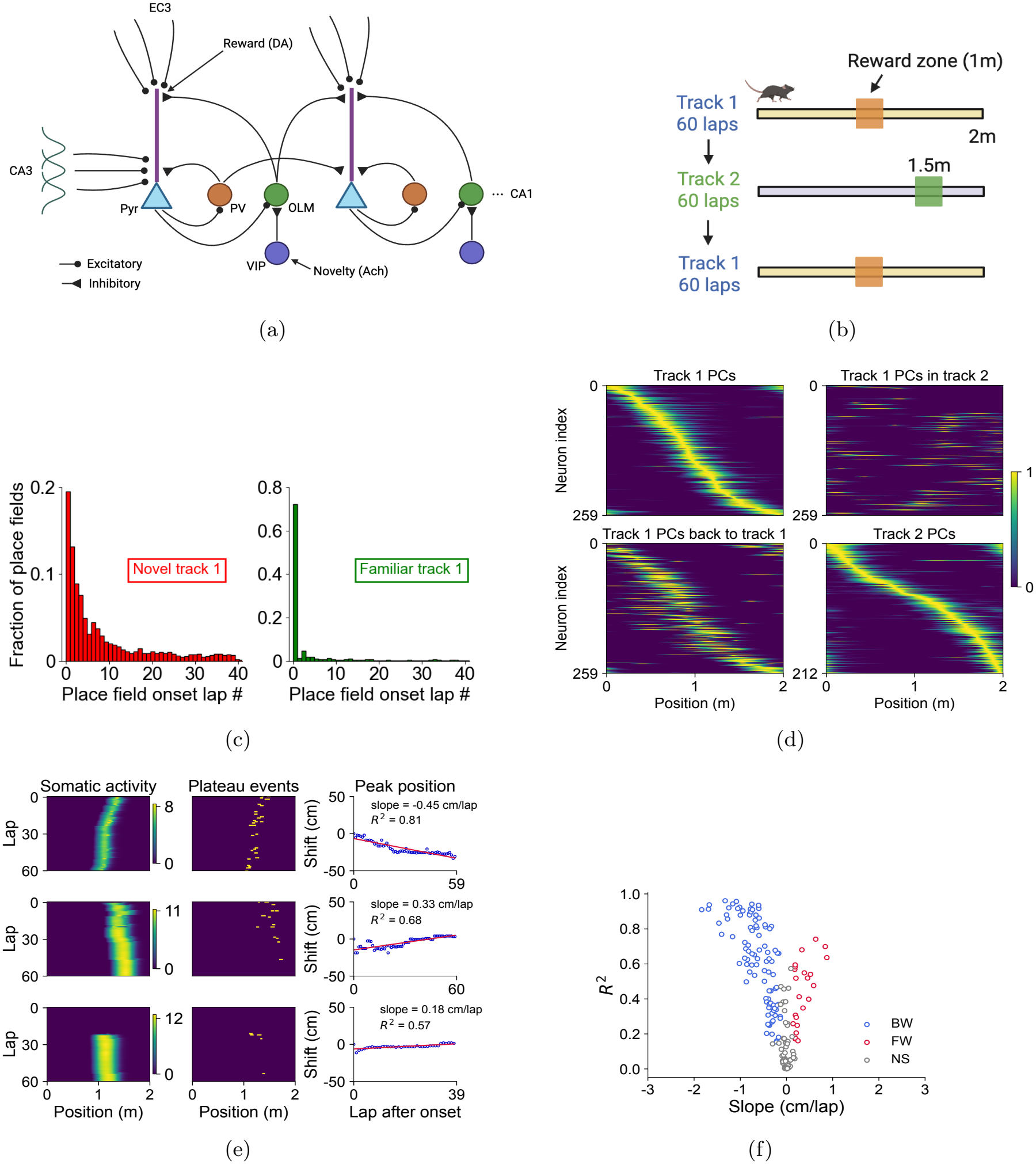
(a) Network diagram of our model. (b) Diagram for the simulated track running task. (c) Histograms of place field onset lap number for the novel (left) and familar (right) track. (d) The cognitive map formed in the first track during 0-60 lap (upper left); The place fields of place cells in the first track completely remapped in the second track during 60-120 lap (upper right); The cognitive map formed during 0-60 lap largely recovered when coming back to the first track during 120-180 lap (lower left). The cognitive map formed in the second track during 60-120 lap (lower right). (e) Examples of place fields shift during 0-60 laps (left column), corresponding plateau events (middle column) and linear regression to the activity peak shift of example place fields relative to the first lap after onset (right column). (f) Scatter of shift slopes versus the coefficient of determination (*R*^2^) for all place cells. BW for backward. FW for forward. NS for no shift.

In our model system, the outputs of pyramidal cells connect to two types of interneurons, PV+ basket interneurons that provide peri-somatic inhibition, and OLM interneurons that provide inhibition of distal dendrites. It has been observed that the activity of OLM interneurons is reduced for tens trials when an animal is introduced into a novel environment [60, 67, 3]. As OLM interneurons receive inputs from both pyramidal cells and VIP interneurons, either pathways are shown to contribute to the OLM disinhibition window.

Upon entering a novel environment, due to weak CA3 synaptic strengths, the activities of pyramidal cells are initially low hence the excitatory pathway to OLM interneurons is greatly reduced [25]. Moreover, exposure to novel environments will activate VIP interneurons by the enhanced release of Ach [64, 71], which also suppresses OLM interneurons. Similarly in our model, upon entering a novel environment, the activity of VIP interneurons will increase instantly and decays exponentially to a baseline level as observed in [64, 45]. In addition with reduced feedback inputs from pyramidal cells, the activity of OLM interneurons is suppressed to provide a transient disinhibition window for generating distal dendritic plateau events and developing place fields [61]. Furthermore, during repeatly traversals of the track, the synaptic strength from OLM interneurons to pyramidal cells increased in a Hebbian manner to gradually decrease the distal dendritic excitability and stabilize newly formed place fields (Methods) [68, 67]. Also, a dopamine ramp function also modulates the distal dendritic excitability to bias the formation of place fields near the reward location [33].

### 2.2 Formation and remapping of the cognitive map

To investigate how our model supports the formation and remapping of place fields, we simulated a virtual animal running on a novel 2m track to obtain a reward at the middle of the track (Fig 1(b)). After 60 laps in the first track, the virtual animal is introduced into another novel 2m track with a reward now located at 1.5m location. After 60 laps in the second track, the virtual animal is reintroduced into the first track and runs another 60 laps. We assume the virtual animal fast learn the reward location [45] and the velocity of the virtual animal decreased from 12 cm/s at the beginning of the track to 6 cm/s at the reward location (Fig A.1(a)). We also assume that the dopamine release at CA1 ramps up from 1*×* to 1.4*×* of a baseline level from beginning to the reward location (Fig A.1(b)) [33, 27, 26]. The synaptic strength of EC3-CA1 inputs is modulated by dopamine [72] using a gain factor ramping up following the same pattern as the dopamine release. Inspired by experimental observations [25], we use 400 EC3 input neurons with each input modeled as a Markov chain with a fixed on-off transition matrix. The activity pattern of EC3 inputs shown intermittent onset followed by irregular period of silence (Fig A.1(c)). We use 400 CA3 input neurons with spatial tuning curves tiling the track (Fig A.1(d)). The indexes of these input neurons were shuffled when the virtual animal was introduced to the second novel track. These input neurons were projected onto 625 CA1 pyramidal neurons with synaptic strengths learned by the proposed rule. Each CA1 pyramidal neuron is associated with a PV and an OLM interneuron. Each interneuron receives excitatory synapses from other CA1 pyramidal cells and project inhibitory synapses onto dendrites of pyramidal cells. After entering a novel track, we model the activity of each VIP interneuron as an exponential decay with an uniformly distributed decay rate from 100s to 500s (Fig A.1(e)), consistent with the heterogeneity of VIP responses to a novel environment [45, 64].

When the virtual animal enters a novel track, distal dendrites show abruptly increased activity due to reduced distal dendritic inhibition (Fig A.1(f)). As a result, a large number of place fields are formed during the first several laps upon exposure to a novel track (Fig 1(c), left). After coming back to the first track at lap 120, the distal dendritic activity is much smaller due to the decayed VIP activity during the first running of the same track (Fig A.1(f)). Despite, most place fields formed during the previous running of the track are onset at the first lap (Fig 1(c), right), as also observed in experiments [60]. The population of place fields during the first 60 laps in the first track tile the whole track (Fig 1(d), upper left), shown an over-representation at the reward location, consistent with experimental findings [73]. This over-representation is due to a stronger dendritic activity around reward locations (Fig A.2(a)). During the 60 laps after entering the second novel track, the cognitive map formed in the first track completely remapped (Fig 1(d), upper right). However, after re-sorting, the place fields in the second track still tile the track and clustered around the new reward location at 1.5m (Fig 1(d), bottom right), in align with experiments [73]. When coming back to the first track, the cognitive map formed during the first running of the same track shown a minor level of remapping (Fig 1(d), bottom left), suggesting most place fields in the first track have been stabilized. In contrast, without inhibitory plasticity from OLM to pyramidal cells, the stabilization can be impaired and most place fields in the first novel track show remapping during the second running of the same track (not shown).

Experimental work also shown that place fields gradually shift backward or forward after entering a novel or familiar environment [15, 37]. The place fields in our model also shown such experience-dependent shift upon entering a novel or familar environment (Fig 1(e), left and right column), with plateau potentials occasionally generated during field traversal (Fig 1(e), medium column), as observed in previous experimental work [5, 37]. The slope distribution of all place fields (Fig 1(f)) is also in align with experimental observations [15, 37].

### 2.3 Influence of OLM learning to stabilization of the cognitive map

A recent experimental work shown that optogenetic stimulating/suppressing OLM interneurons when the animal runs into a particular region of a novel track selectively reduces/increases the remapping of place fields located at that region [67]. Next, we investigate how our model can account for these experimental findings by the plasticity of OLM interneuron inhibition. We simulated the virtual animal to run for two 60-lap sessions in a novel 2m track (Fig 2(a)). When the virtual animal runs into the 0.6m to 1.2m region of the track, the activity of OLM interneurons were multiplied by a gain factor of 1.3 times to simulate the stimulation of OLM interneurons at this region. This corresponded to a suppression of the distal dendritic activity at the stimulated region (Fig A.2(b)). As a result, the cognitive map during the first session shown a clear under-representation at the stimulated region (Fig 2(b)). Furthermore, increased OLM activity at the stimulated region induces a stronger Hebbian potentiation of synapses from OLM interneurons to pyramidal cells with firing fields located within the stimulated region (Fig A.2(c)). During the second session, many place fields at unstimulated regions are remapped but place fields within the stimulated region are largely stabilized (Fig 2(c), Fig 2(f)), consistent with experimental findings [67]. Due to the stronger inhibitory strength at the distal dendrites, place cells with fields in the stimulated region were more difficult to elicit strong dendritic depolarization hence were more stable than those place cells with fields outside. We also simulate the inhibition of the activity of OLM interneurons by multiplying a discounting factor 0.8 in the 0.6m to 1.2m region (Fig 2(a)). This led to an increase of the distal dendritic activity at the inhibited region (Fig A.2(d)). Therefore, significantly more place cells are formed within the inhibited region during the first novel session (Fig 2(d)), as observed in experiments [67].

**Figure 2:**
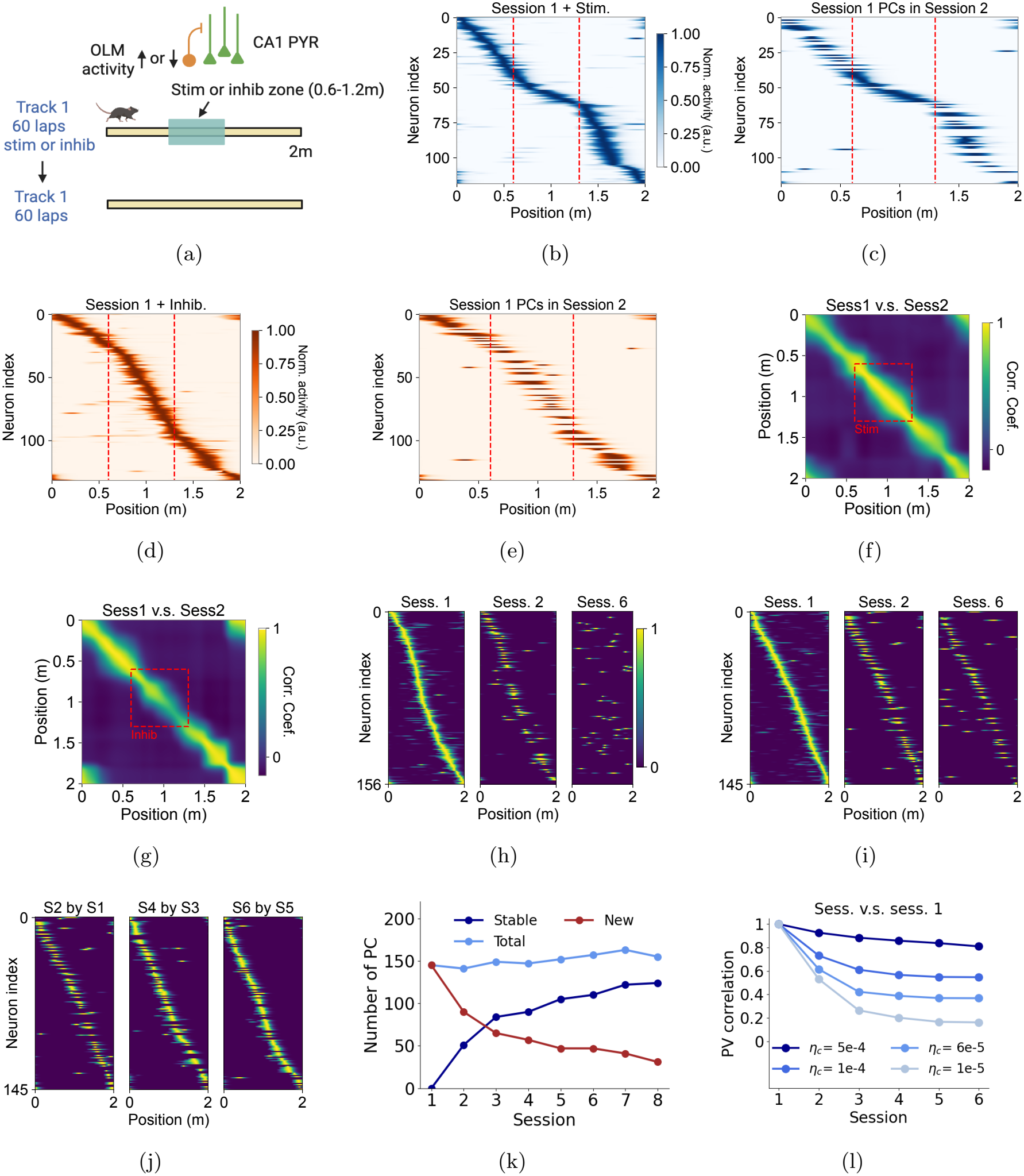
(a) Diagram of simulated optogenetic manipulations of OLM interneurons. (b, c) The cognitive map during the first session (b) and the second session (c) when OLM interneurons are stimulated. (d, e) The cognitive map during the first session (d) and the second session (e) when OLM interneurons are suppressed. (f, g) The population vector correlation matrix between cognitive maps in session 1 versus session 2 when OLM interneurons are stimulated (f) and suppressed (g). (h, i) The remapping dynamics of cognitive maps under the learning rate of OLM interneurons *η*_*c*_=1e-5 (h) and *η*_*c*_=5e-4 (i). (j) The remapping dynamics of the map compared to the previous session under *η*_*c*_=3e-4. (k) The number of place cells with stabilized or newly formed place fields. (l) The PV correlation of cogntive maps compared to the first session under different OLM learning rates.

Due to reduced OLM activity, the inhibitory strength from OLM interneurons to place cells with fields located in the inhibited region were weaker after learning during the first session (Fig A.2(e)). In contrast to stimulated case, place cells with fields within the inhibited region were less stable and, thus, showing a more significant remapping during the second session (Fig 2(e), Fig 2(g)).

Next, we elaborate how the learning rate of synaptic strength from OLM interneurons to pyramidal cells control the level of remapping and the speed of stabilization of the cognitive map in a novel environment. We simulated the virtual animal to run for six 60-lap sessions in a novel 2m track. First, the learning rate of OLM inhibitory strength *η*_*c*_ is set at a relatively low level (*η*_*c*_ = 1e-5). Under this setting, the place cells formed during the first session show significant remapping during subsequent sessions (Fig 2(h)). However, when the *η*_*c*_ is increased to 5e-4, the remapping of the spatial map becomes much slower than the case with a smaller learning rate (Fig 2(i)). Under a high learning rate (3e-4), the remapping of the map compared to the map during the previous session gradually reduced (Fig 2(j)). More generally, an increased learning rate led to a more slowly decreasing population vector (PV) correlation between spatial maps during the first session and each subsequent sessions (Fig 2(l)). This implies that more and more place cells have stable fields between consecutive sessions [70]. Therefore, a higher fraction of place cells became stabilized as experience increased (Fig 2(k), Fig A.2(f)) and the speed of stabilization is faster with a larger learning rate (Fig A.2(g), Fig A.2(h)).

### 2.4 Drift of the cognitive map by fluctuated intrinsic excitability

Previous experiments shown that place fields of CA1 pyramidal cells gradually remap even when the animal repetitively traverses a highly familiar environment across multiple days or weeks [74, 24]. Recent experimental studies shown that difference of the intrinsic excitability of place cells account for their representation drift across days [10, 51]. Inspired by these experimental observations, we next introduce fluctuations of intrinsic excitability into our model and investigate the long-term dynamic of place fields across multiple days.

We simulated the virtual animal to run a linear track for a 120-lap session every day in eight consecutive days. In this task, we use Ornstein–Uhlenbeck (OU) processes to model the fluctuations of firing thresholds of CA1 neurons (Fig 3(a)). With fluctuated thresholds, many place cells shown drifted fields between consecutive days even when the track has been highly familiar (Fig 3(b)). In the absence of fluctuated thresholds, the cognitive maps during the several days are quite stable, without significant remapping across days (Fig A.2(i)). It’s observed that the fluctuated excitability provides a pool of CA1 pyramidal cells with higher excitability to preferentially encode memory at a particular time period [57, 7, 62]. Similarly, a previous experimental study shown that the intracellular properties such as action potential (AP) thresholds and burst propensities of CA1 neurons pre-determine whether neurons become place cells or silent cells after entering an environment [18]. Next, we show how cellular properties of CA1 neurons can predict their future state across days. To begin with, we categorized the future state of place cells in a previous day based on changes of their place field locations in the next day, either stabilized, remapped, silent or becoming active non-PC (Fig 3(c)). The pool of place cells has relatively low threshold before running in day 1 (Fig 3(d)). Within the place cell population, the pool of place cells that becomes silent in the next day (day 2) typically has higher thresholds than most remapped or stabilized cells already before running at day 2 (Fig 3(d)). Despite remapped and stabilized place cells have a similar level of thresholds (Fig 3(d)), the OLM inhibitory strength of stabilized place cells is typically much larger than remapped place cells at the beginning of day 2 (Fig 3(e)). Within the pool of silent cells in day 1, a proportion with reduced thresholds in day 2 turned into place cells to compensate the silencing of some day 1’s place cells in day 2 (Fig 3(f)). As a result, the number of place cells roughly remains constant across days despite cellular turnover (Fig 3(g)), which is in align with previous experimental observations [74]. Furthermore, most cells are active only for a number of days (Fig 3(h)), and the shift of centroids of place fields increases with time (Fig 3(i)), as also observed in previous experiments [74, 24].

**Figure 3:**
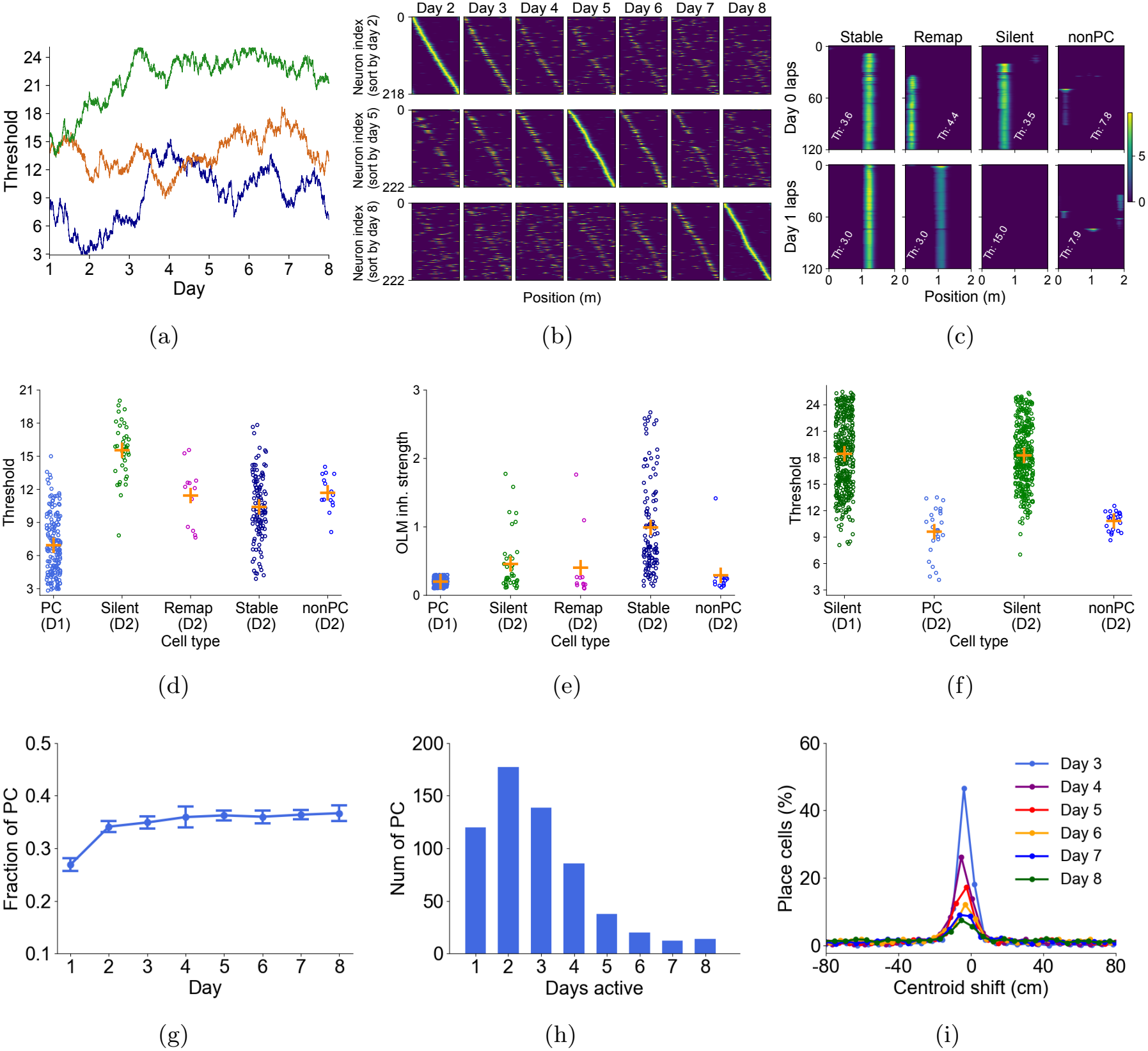
(a) Three examples of sample paths for the stochastic fluctuated thresholds. (b) Place fields dynamics across multiple days for place cells found in day 2 (top row), day 5 (middle row) and day 8 (bottom row). (c) Examples of place cells that become stable, remapped, silent or non-PC across days. (d) The scatter plots of thresholds for place cells on day 1 and thresholds for their different types of fates on day 2. (e) The scatter plots of OLM inhibitory synaptic strength for place cells on day 1 and that for their different types of fates on day 2. (f) The scatter plots of thresholds for silent cells on day 1 and thresholds for their possible types of fates on day 2. (g) The fraction of place cells across days. (h) The histogram of the number of days in which a place cell is active. (i) The distribution of place field centroid shifts after different days compared to the first day.

## 3. Discussion

In this study, we proposed a computational model of the CA1 place cell network to provide a unified account of possible mechanisms for the formation, stabilization and drift of spatial cognitve maps. In our model, OLM interneurons played a key role by providing a transient disinhibition window to recruit a great amount of field-forming plateau events during first several laps in a novel environment. Furthermore, our model potentiates the inhibitory connections from OLM interneurons to place cells in a Hebbian manner after place fields formation. As a result, the dendritic exctiation keeps reduced to allow place fields becoming stabilized due to rare occurence of plateau events outside current fields. Our simulation results recaptures the experimental observations that optogenetically activate and suppress OLM interneurons lead to a more stable and unstable cognitive map respectively. By modeling backpropagated somatic firing into distal dendritic compartments, the place fields formation is accompany with a gradual shift dynamic before fully stabilized. Motivated by recent new experimental findings, we model the fluctuations of intinsic excitability (i.e. firing thresholds) by OU processes, which captures the turnover between active place cells and silent cells. Our results shown cross-day drift dynamics of place fields with several key statistics in align with experimental observations. Our results revealed that one major function of CA1 neuronal circuits is to dynamically tune the balance between flexibility and stability of spatial representations, both through adapting the distal dendritic excitability and fluctuated intrinsic excitability.

The study [25] proposed a model about how EC3 inputs drive the generation of plateau events at distal dendrites of CA1 pyramidal cells. In their model, EC3 axons are modeled as independent on-off Markov chains and are randomly connected to CA1 pyramidal neurons. Plateau events are generated on pyramidal cells if their summed inputs from EC3 go across a certain threshold. With both experiments and modeling, the same study made the key observation that plateau events are more frequently occurs at the position where reward is provided. As a result, place fields are over-represented at the reward location, as also reproduced by our model. This study [25] also conceptually proposed that the increasingly emergent place fields might recruit distal dendritic targeting OLM interneurons to gradually ramp up the dendritic inhibition and reduce plateau generation probability. This feedback control loop is subsequently confirmed in experiments performed by [67] where optogenetically exciting or inhibiting OLM interneurons leads to decreased or increased dendritic plateau events rate, respectively (also see [69]).

Inspired by observations that the activity of dendritic-targeted interneurons is suppressed transiently upon entering a novel environment [60, 3], the study [49] proposed a single-neuron model where a putative exponentially-decayed novelty signal suppresses dendritic-targeted interneurons and amplifies somatic-targeted interneruons to allow dendritic spikes generation during the transient disinhibition window of distal dendrites. The same study simulated the formation of a single place field and observed an increased difficulty to perturb the place field by noise as more trials are performed. Hebbian-like inhibitory plasticity of OLM interneurons is observed in [68] where coactivation of OLM interneurons and CA1 pyramidal cells has been shown to potentiate the inhibitory synaptic strength between them. Subsequent work [67] further demonstrated that optogenetically potentiating OLM inhibition of pyramidal cells leads to better stabilization of a spatial map where the stimulus is imposed on, as reproduced by our model. Therefore, existing evidences support that dendritic inhibition by OLM interneurons provided a key knob for tuning the tradeoff between flexibility and stability of the cognitive map.

Another phenomena of hippocampal place fields is the experience-dependent shift during initial laps upon entering either a novel or familiar environment [15, 41, 21]. An early model [41] proposed that the asymmetric kernel of STDP can account for the gradual backward expansison of place fields during repetitive traversals of a linear track. However, more recent experimental work shown that place fields can shift either backward or forward [15], and furthermore, the non-trivial shifting slopes can hardly explained by STDP with micro-seconds timescales [37]. Motivated by these observations, the study [37] proposed a synaptic plasticity rule based on BTSP of spiking neurons where spikes of post-synaptic neurons are treated as complex spikes with a certain probability. The proposed plasticity rule extends the STDP update rule to operate at seconds-timescale by using a much longer time constants for the kernel. With synaptic weight normalization, their simulation results shown a preferential generation of complex spikes within field traversals which drives backward or forward shifted place fields similar to what observed in experiments. Unfortunatedly, the same study does not provide a mechanical-level modeling of how such within-field complex spikes are generated.

Recent advancement of all-optical electrophysiology in CA1 dendrites shown that the non-linear response of distal dendrites to somatic spikes can be abstracted as a spike-rate accelerometer due to interactions of diverse ion channels [48]. As a result, subsequent works further observed that complex spikes are more frequently generated at a certain firing rate due to successfully back-propagated spikes [34]. Inspired by these electrophysiological insights, we have modeled the transmission of back-propagated activity from soma to distal dendrites so that complex spikes (plateau potentials) can be occasionally generated by cooperative interactions of EC3 inputs and somatic firing driven by CA3 inputs [63]. As our results shown, our model recaptured the shift dynamics of place fields (Fig 1(e), Fig 1(f)) and provided a more clear perspective on how plateau potentials might be generated by interactions of different excitory and inhibitory inputs.

Motivated by experimental works of BTSP in CA1 [5, 6], the study [42] proposed a weight-dependent and bidirectional plasticity rule for CA3-CA1 synapses that can flexibly translocate an existing place field to a new location following an instructive signal. The rationale of the proposed rule is that the change of strength of a synapse should depend on its current strength so that synapses with larger strength have stronger tendency to be depressed than potentiated and vice versa. With weight dependence, plateau potentials away from existing fields can form a new field and cancel the existing field, as a result, rapidly translocate the place field within one or a few trials. Nevertheless, the flexible translocation of a place field can be also recaptured by a homeostatic weight normalization added on a pure-potentiation rule [37]. To avoid discontinuous update by weight normalization, our model of CA3-CA1 plasticity adopts a threshold so that input synapses with eligibility traces smaller than the threshold are depressed. Therefore, our model can also rapidly translocate existing place fields because eligibility traces of inputs driving existing place fields have already decayed below the threshold when a plateau potential away from it arrives. Such coincidence-based synaptic depression has also been observed recently in an experimental study [23]. Nonetheless, using either weight dependence or weight normalization in our model for ensuring bidirectionality leads to similar results.

A study [55] proposed a Hebbian/anti-Hebbian network with similarity matching objective to simulate place fields observed in CA1 and posterior parietal cortex (PPC). By adding noises into the synaptic learning rule, the simulated place fields show drift dynamics similar to experimental observations by roaming around multiple possible optimums in a degenerate solution space. Although synaptic turnover has been observed in previous studies of hippocampus [4, 52], whether observed spine turnover reflect ongoing learning or synaptic noise remains controversial [14]. Furthermore, experimental studies [1, 23] also shown that CA3 inputs are typically organized as synaptic clusters with multiple co-activated inputs clustered within 10 *µ*m with each other. Such functional synaptic clusters are quite stable and are less probable to be perturbed by synaptic noise [56, 52].

Another mechanism underlying place fields drift might be long-term fluctuations of intrinsic excitability. Studies [7, 62, 43, 57] have observed CA1 or amygdala pyramidal cells with higher excitability, called an engram, are preferentially allocated to represent fear memory at a particular time. Furthermore, due to slow fluctuations of intrinsic excitability, the pool of highly excitable and less excitable cells can turnover so that previously highly excitable cells become less excitable and vice versa [57, 7, 62, 43, 40, 9]. Inspired by these studies, a computational study [13] proposed a recurrent network model with random thresholds that simulated the change of constituting cells of the engram for encoding a same memory across multiple days. A previous intracellular study of CA1 place cells [18] observed a similar allocation process such that neurons with smaller AP thresholds and higher burst propensities are preferentially allocated to be place cells. Moreover, two subsequent experimental studies [51, 10] also found that those CA1 pyramidal cells with unstable fields across days are cells with lower excitability than cells with stable fields. Therefore, the fluctuation of intrinsic excitability is an important but under-explored mechanism that contributes to long-term drift of place fields. As our results shown, by incoporating fluctuated thresholds, our model recaptured cross-day drift dynamics of place fields observed in previous studies [74, 24].

A possible mechanism for the fluctuation of intrinsic excitability might be homeostatic plasticity of intrinsic excitability of CA1 pyramidal cells due to slowly increased current from Kv1.1 channels [44]. Alternatively, it’s possible that proteins like CCR5 slowly released in strongly excited neurons effectively reduce their intrinsic excitability and lead to a turnover between highly and lowly excited cells [62]. Furthermore, adult neurogenesis in DG recruited newly born neurons into hippocampal circuits and possibly driven a reconfiguration of intrinsic excitability of CA1 neurons [19]. As a result, it’s observed that exercise, that can speed up neurogenesis, also increases the speed of CA1 representation drift [12]. An experimental study observed that representation drift during sessions within a single day only depends on the experiences (i.e. laps of traversals) within an environment, regardless of time passed [30]. Such within-day and experience-driven drift can be explained as a manifestation of BTSP-driven place fields remapping and shift dynamics during a relatively short period of time when intrinsic excitability does not change significantly. In a similar vein, another study of cross-day representation drift observed that experience-driven drift happens mainly by translocating the place fields location [22]. In contrast, the same study observed that time-driven drift can only change the activity rates of place cells without changing field locations, which possibly results from fluctuations of intrinsic excitability [51, 10].

A putative function of CA1 representation drift might be timestamping the different experiences during traversing a same environment [59, 38, 39]. Accordingly, timing and order for repetitively traversing an environment can be faithfully decoded by analyzing the populational correlation decay of spatial maps collected at different time periods [59, 13]. Alternatively, CA1 representation drift might be important to ensure cognitive flexibility by gradually “forgetting” existing place-reward associations that are already invalid [2, 16]. Following this function, a study [17] observed that increased neurogenesis, that also increased representation drift [12], greatly speeds up the reversal learning in a water maze task through reducing proactive inteference from the old platform location.

Several works observed that dopamine release in VTA [26], CA1 [27, 33] or striatum [28, 32] ramps up when animals is approaching the reward location in linear track like tasks. A study also observed that the dopamine ramping signal in CA1 from VTA projections is important for stabilizing the spatial map and driving place field over-representation around the reward location [33]. Dopamine ramps can increase the distal dendritic excitability by suppressing A-type Kv4.2 potassium currents [72, 66]. As a result, plateau event rates increase significantly near the reward location and result in a denser formation of place fields around the reward, as captured by our model.

## 4. Methods

In our model, each CA1 pyramidal neuron consists of two compartments, the somatic region and the distal dendritic region. The vector for the activity of distal dendrites of pyramidal cells, *r*_*d*_, is given by,

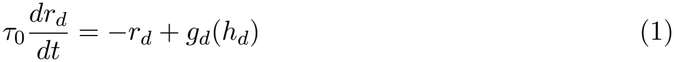

where *τ*_0_ is the time constant and *g*_*d*_(*h*_*d*_) is a non-linear threshold function given by [*h*_*d*_]^+^. *h*_*d*_ is the inputs to the distal dendrites given by,

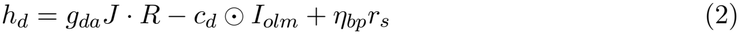

where *R* is the vector for firing rates of EC3 neurons with synaptic strength matrix *J* and dopamine gain *g*_*da*_, *I*_*olm*_ is the vector for activity of OLM interneurons with synaptic strength vector *c*_*d*_, *r*_*s*_ is the vector for firing rates of the somatic compartment of pyramidal cells and *η*_*bp*_ is the efficacy of the backpropagated transmission from the somatic compartment to distal tuft dendrites. *I*_*olm*_ is determined by,

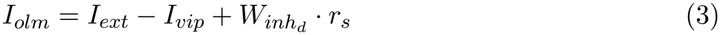

where *I*_*ext*_ is a constant external inputs to OLM interneurons which leads to a tonic activity of OLM interneurons, *I*_*vip*_ is the inhibitory inputs provided by VIP interneurons to OLM interneurons with the following form,

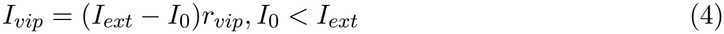

where *I*_0_ is the initial inputs upon novelty exposure and *r*_*vip*_ is the vector for activity of VIP interneurons that modeled the novelty response after entering a novel environment at time *t*_0_ by following an exponentially decayed function [45, 64],

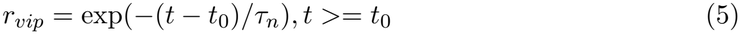

where *τ*_*n*_ is the decay rate sampled from a uniform distribution (Table A.1). As the novelty response of VIP interneurons decreases, the baseline activity of OLM interneurons gradually increases from *I*_0_ to *I*_*ext*_, plus the feedbacked somatic activity with synaptic strength matrix 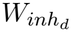.

Learning of OLM interneuron synaptic strengths follows a Hebbian-like rule,

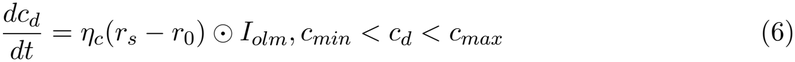

where *r*_0_ is a threshold for potentiation or depression and *η*_*c*_ is the learning rate, *c*_*min*_ and

*c*_*max*_ are the lower and upper bound of *c*_*d*_.

The somatic activity, *r*_*s*_, of pyramidal neurons is given by,

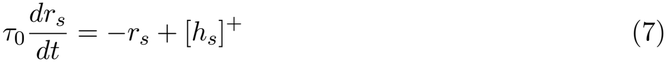

where *h*_*s*_ is the input vector to the soma given by,

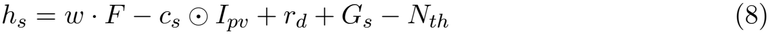

where *F* is a vector for the firing rates of CA3 neurons with synaptic strength matrix 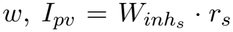 is the vector for activity of PV soma-targeted interneurons with the inhibitory synaptic strength vector *c*_*s*_ and excitatory synaptic strength matrix *W*_*inhs*_, *G*_*s*_ is a constant external current and *N*_*th*_ is the vector of firing thresholds. In simulated experiments of Secition 2.4, the fluctuations of thresholds follow an OU process given by the stochastic differential equation (SDE),

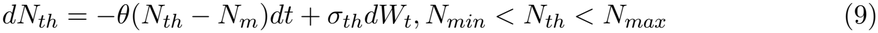

where *N*_*m*_ is the reverted mean value, *θ* is the speed of mean reversion, *σ*_*th*_ is the standard deviation of noise, *dW*_*t*_ is a standard normal distribution, *N*_*min*_ and *N*_*max*_ are the lower and upper bound of *N*_*th*_.

The learning of CA3 to CA1 synaptic strengths is formulated by a BTSP-like rule,

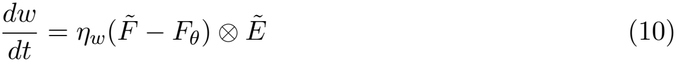

where *η*_*w*_ is the learning rate, *F*_*θ*_ is the potentiation/depression threshold, 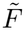 is the vector for eligibility traces of CA3 inputs given by,

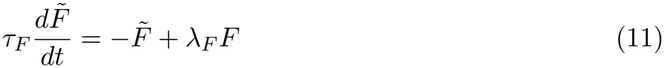

where *τ*_*F*_ and *λ*_*F*_ are the time constant and the scaling factor, respectively. 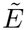 is the vector for instructive signals computed by,

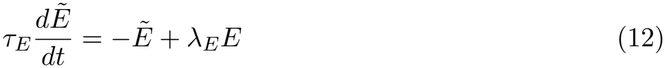

where *τ*_*E*_ and *λ*_*E*_ are the time constant and the scaling factor, respectively. The *i*-th element of *E, E*_*i*_ is a binary function that takes value of 1 when a plateau event happens on the *i*-th CA1 neuron and 0 otherwise, which is given by,

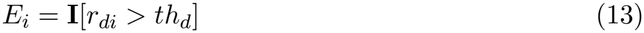

where **I**[] is the indicator function, *r*_*di*_ is the activity of the distal dendritic compartment of the *i*-th CA1 pyramidal cell and *th*_*d*_ is the threshold for triggering plateau events.

EC3 inputs *{R*_*i*_, *i* = 1, …, *N*_*EC*3_*}* are modeled as on-off Markov chains [25] with transition matrix 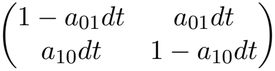 with *a*_01_ and *a*_10_ the transition rate from 0 to 1 and from 1 to 0, respectively.

CA3 inputs *{F*_*i*_, *i* = 1, …, *N*_*CA*3_*}* are computed by,

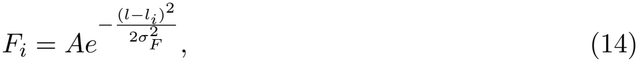

where *l* is the animal’s position, and *l*_*i*_ is the centroid of the place field of the *i*-th CA3 input. *l*_*i*_ uniformly tile the whole track (Fig A.1(d)). *σ*_*F*_ is the standard deviation of place fields of CA3 inputs. The parameters and their values used in this paper are summarized in Table A.1.

## Acknowledgements

This work was supported by National Natural Science Foundation of China (12305055).

## Appendix A.

**Figure A.1:**
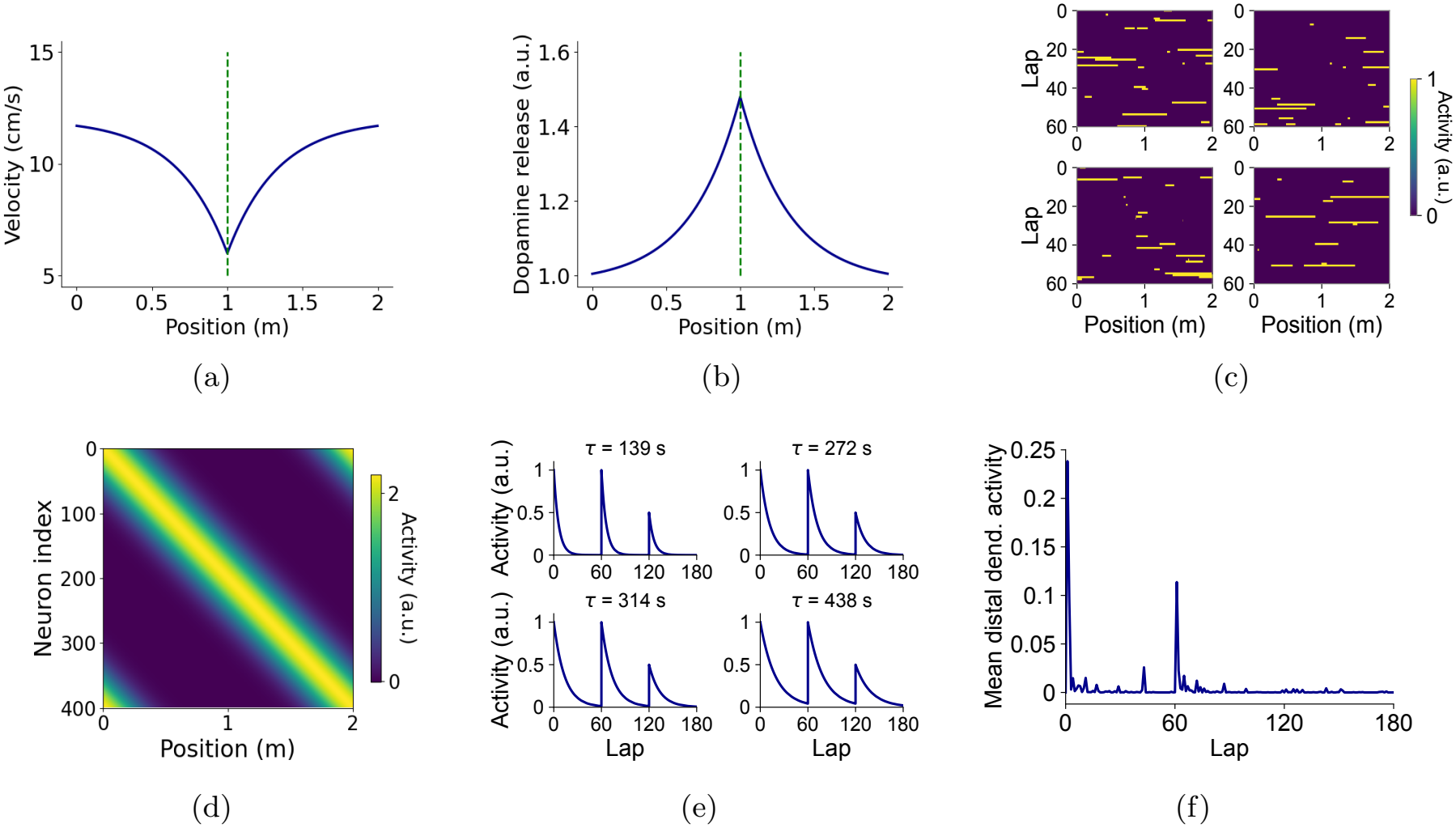
(a) The velocity of the virtual animal versus position along the track in Section 2.2. (b) The dopamine ramp in CA1 versus position. (c) Four examples of the activity patterns of EC3 inputs. (d) The spatial map of CA3 input neurons. (e) Four examples of the activity of VIP interneurons with different decay rates. The second entering into the first track leads to one half of VIP activity compared to the first exposure due to reduced novelty. (f) The mean activity of distal dendrites across laps.

**Figure A.2:**
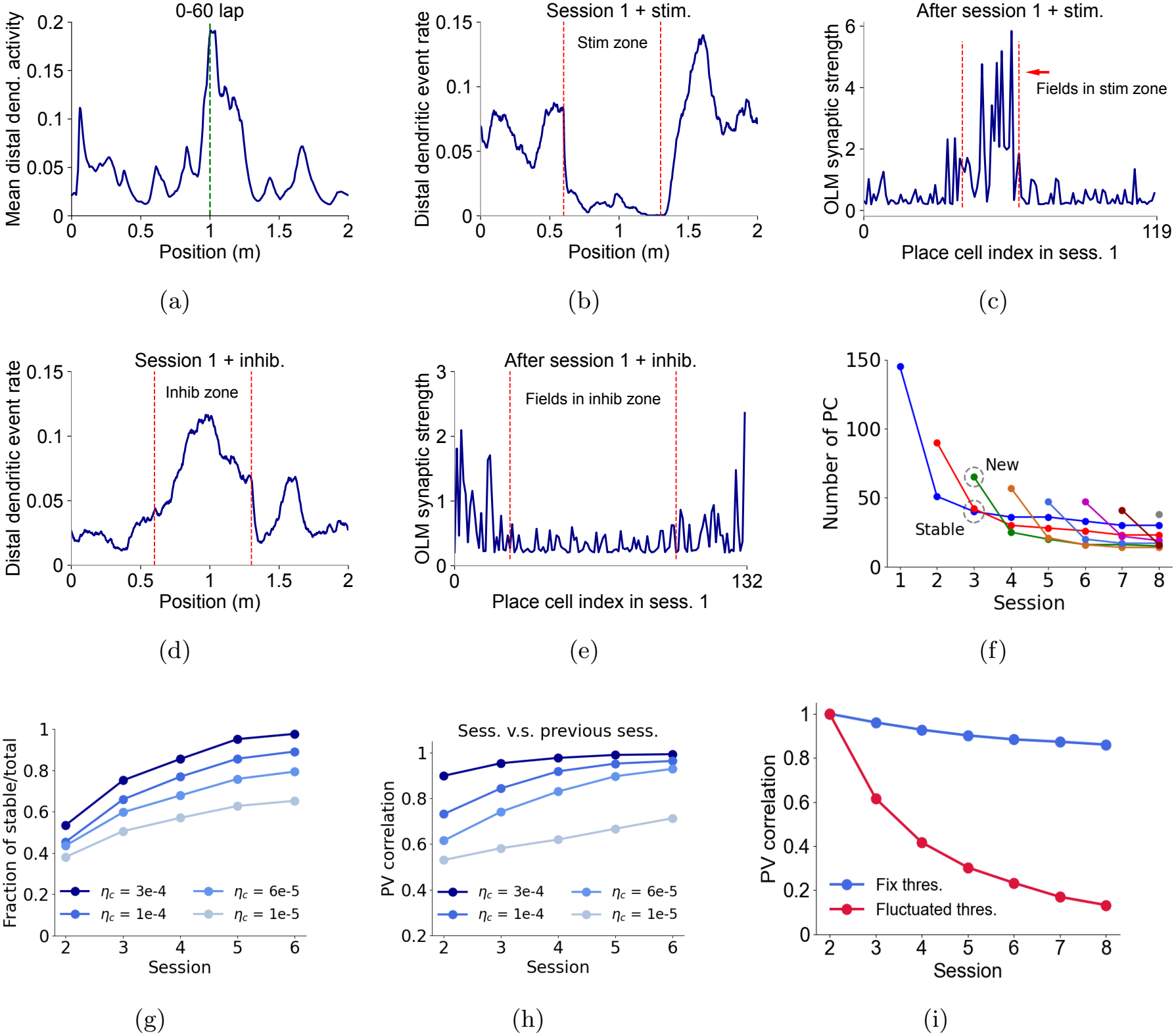
(a) The mean activity of distal dendrites versus position along the track. (b, d) The plateau events rate at distal dendrites versus position when OLM interneurons are stimulated (b) and inhibited (d). (c, e) The strength of synapses from OLM interneurons to place cells sorted by field locations when OLM interneurons are stimulated (c) and inhibited (e). (f)The number of place cells that first appear on each session and maintain a consistent place fields on subsequent sessions. (g) The fraction of stable place cells across sessions under different OLM learning rates. (h) The PV correlation of the cognitive map in each session compared to the previous session under different OLM learning rates. (i) The PV correlation of the cognitive map in each session (day) compared to the first session (day) with fixed thresholds or fluctuated thresholds.

**Table A.1:** Summary of parameters.

| Name | Value | Description |
|---|---|---|
| L | 2 | Track length |
| *dt* | 0.06 | Time bin |
| *N<sub>EC3</sub>* | 400 | Number of presynaptic EC3 neurons |
| *N<sub>CA3</sub>* | 400 | Number of presynaptic CA3 neurons |
| *N<sub>CA1</sub>* | 625 | Number of postsynaptic CA1 neurons |
| *N<sub>OLM</sub>* | 625 | Number of CA1 OLM interneurons |
| *N<sub>PV</sub>* | 625 | Number of CA1 PV interneurons |
| *N<sub>VIP</sub>* | 625 | Number of CA1 VIP interneurons |
| *N<sub>min</sub>* | 3 | Lower bound of *N<sub>th</sub>* |
| *N<sub>max</sub>* | 25 | Upper bound of *N<sub>th</sub>* |
| *N<sub>m</sub>* | 14 | Revert mean of the OU process |
| *G<sub>s</sub>* | 1 | Constant external current to soma |
| *N<sub>bins</sub>* | 300 | Number of spatial bins |
| *η<sub>w</sub>* | 0.1 | Learning rate CA3-CA1 synapses |
| *η<sub>c</sub>* | 3e-4 | Learning rate of OLM-CA1 synapses |
| *η<sub>bp</sub>* | 0.2 | Strength of backpropagated transmission |
| *I<sub>ext</sub>* | 5 | External inputs to OLM interneurons |
| *I*<sub>0</sub> | 0 | Initial inputs to OLM interneurons |
| *τ<sub>n</sub>* | U(10e1, 50e1) | Time constant for decay of VIP interneuron activity |
| *τ*<sub>0</sub> | 0.5 | Time constant for somatic and dendritic activity |
| *τ<sub>F</sub>* | 2 | Time constant for eligibility trace of CA3 inputs |
| *λ<sub>F</sub>* | 1.5 | Scaling factor for eligibility trace of CA3 inputs |
| *τ<sub>E</sub>* | 0.2 | Time constant for instructive signals |
| *λ<sub>E</sub>* | 0.2 | Scaling factor for instructive signals |
| *c<sub>s</sub>* | 0.5 | Inhibitory synaptic strength from PV to pyramidal cells |
| *r*<sub>0</sub> | 0.2 | Threshold for OLM synaptic potentiation/depression |
| *c<sub>min</sub>* | 0.2 | Lower bound of *c<sub>min</sub>* |
| *c<sub>max</sub>* | 3 | Upper bound of *c<sub>max</sub>* |
| *θ* | 0.0001 | Speed of mean reversion |
| *σ<sub>th</sub>* | 0.1 | Standard deviation of noise |
| *A* | 2.2 | Amplitude of place fields of CA3 inputs |
| *σ<sub>F</sub>* | 0.1 | Standard deviation of place fields of CA3 inputs |
| *F<sub>θ</sub>* | 0.8 | Potentiation/depression threshold for CA3-CA1 learning |
| *th<sub>d</sub>* | 0.8 | Threshold for triggering plateau potential events |
| *a*<sub>01</sub> | 0.01 | Transition rate from 0 to 1 for EC3 inputs |
| *a*<sub>10</sub> | 0.4 | Transition rate from 1 to 0 for EC3 inputs |
| *J* | 𝒩(0, 0.5) | Strength matrix from EC3 to CA1 pyramidal cells, *N<sub>CA1</sub>* × *N<sub>EC3</sub>* |
| *W<sub>inh<sub>d</sub></sub>* | 0.01 · ℬ(1, 0.6) | Strength matrix from pyramidal cells to OLM interneurons, *N<sub>OLM</sub>* × *N<sub>CA1</sub>* |
| *W<sub>inh<sub>s</sub></sub>* | 0.05 · ℬ(1, 0.6) | Strength matrix from pyramidal cells to PV interneurons, *N<sub>PV</sub>* × *N<sub>CA1</sub>* |
| *w* | 𝒩(0, 0.04) | Initial strength matrix from CA3 to CA1 pyramidal cells, *N<sub>CA1</sub>* × *N<sub>CA3</sub>* |

## Notes

### Competing Interest Statement

The authors have declared no competing interest.

